# Early-life adversity alters the development of corticotropin-releasing hormone-expressing neurons and their synaptic connections in the central nucleus of the amygdala

**DOI:** 10.64898/2026.12.13.773741

**Authors:** Hannah D. Lichtenstein, Lucas M. Smith, Khushbo Nabizada, Mikayla N. Kendall, Faith Kamau, Sylvie S. Heist, Michelle K. Sequeira, Jessica L. Bolton

**Affiliations:** Neuroscience Institute and the Center for Neuroinflammation and Cardiometabolic Diseases, Georgia State University, Atlanta, GA

**Keywords:** early-life adversity, central nucleus of the amygdala, corticotropin-releasing hormone, inhibitory synapses, neurodevelopment, sex differences

## Abstract

Early-life adversity (ELA) is a risk factor for developing neuropsychiatric disorders like depression, which often involve aberrant stress reactivity and anhedonia. The central nucleus of the amygdala (CeA) is a stress-sensitive region involved in threat- and reward-related behaviors. Previous work investigating another stress-related brain region, the paraventricular nucleus of the hypothalamus (PVN), has shown that increased excitatory synapses onto corticotropin-releasing hormone (CRH)-expressing neurons is associated with increased threat reactivity in males later in life. However, it is unknown whether the effect of ELA on CRH+ neuronal development is conserved in other CRH-dense regions in the stress circuit, like the CeA. First, we identify a distinct, delayed developmental time course of CeA-CRH+ neurons compared to PVN-CRH+ neurons. Furthermore, we find that ELA specifically decreases inhibitory synapses onto CeA-CRH+ neurons, and that somatic inhibitory synapses may be particularly vulnerable to ELA. Interestingly, we find that CeA-CRH+ neurons may compensate for aberrant inhibitory synapse development by fluctuating neuronal volumes at the population level, as well as at the individual-cell level. In sum, this is the first study to examine the effect of ELA on the synaptic development of one of the largest stress-sensitive hubs of CRH+ neurons in the brain, and to identify key differences in CeA-CRH+ vs. PVN-CRH+ neuronal maturation.

**Highlights:**

- CeA-CRH+ neurons have a distinct developmental time course from PVN-CRH+ neurons.
- ELA decreases inhibitory synapses onto CeA-CRH+ neurons, particularly on the soma.
- Fluctuating neuronal volumes may compensate for aberrant synapse development.

## 1. Introduction

Adverse early-life experiences, such as poverty or neglect, are associated with alterations of structural and functional brain maturation (Tooley et al., 2021) and significant emotional/cognitive vulnerabilities (Bick & Nelson, 2016; Luby et al., 2017; McLaughlin et al., 2019; Short & Baram, 2019). Early-life adversity (ELA) is well-known as a robust risk factor for the development of neuropsychiatric disorders such as depression, which tend to be characterized by abnormal stress responses and dysregulated/aberrant reactivity of the hypothalamic pituitary adrenal (HPA) axis (Bick & Nelson, 2016; Danese & McEwen, 2012; Heim & Binder, 2012; Insel, 2009; Luby et al., 2020; McLaughlin et al., 2019; Stout & Nemeroff, 1994; Watson & Mackin, 2006). Importantly, this dysregulation of the HPA axis during ELA can alter how an individual may respond to future stressors by impacting the maturation of stress-responsive brain areas and circuits, down to the level of synapses (Bolton et al., 2022; Gunn et al., 2013).

Recent work in the field has examined mechanistically how ELA impacts the development of the paraventricular nucleus of the hypothalamus (PVN), which contains stress-sensitive corticotropin-releasing hormone (CRH)-expressing neurons that govern the neuroendocrine response to stress, by utilizing the robust and well-characterized model for resource scarcity, the limited bedding and nesting (LBN) model (Bolton et al., 2022; Gilles et al., 1996; Gunn et al., 2013; Molet et al., 2014; Mroue-Ruiz et al., 2024; Rice et al., 2008; Walker et al., 2017). The LBN model incorporates an impoverished environment during postnatal days (P)2-10, and provokes unpredictable maternal care, leading to enduring deficits in cognitive (Brunson et al., 2005; Ivy et al., 2010) and emotional (Bolton, Ruiz, et al., 2018; Molet et al., 2016) functions, such as anhedonia (Bolton et al., 2022; Bolton, Molet, et al., 2018) and aberrant stress responsivity (Bolton et al., 2022). Importantly, we have found that this model for ELA confers increased functional excitatory synapses onto PVN-CRH+ neurons (Bolton et al., 2022; Gunn et al., 2013), and the augmented excitatory input onto these stress-sensitive neurons underlies the ELA-induced aberrant stress responses, as normalization of excitatory synapses onto PVN-CRH+ neurons prevents the development of aberrant stress reactivity (Bolton et al., 2022; Singh-Taylor et al., 2018). However, although CRH+ neuronal development has been characterized in the PVN, it is unknown whether the impact of ELA on CRH+ neuronal development is conserved in other CRH+ neuronal hubs in the brain.

The central nucleus of the amygdala (CeA), like the PVN, also maintains a large, dense population of CRH+ neurons, primarily in the lateral subregion of the CeA (Wang et al., 2021), and has reciprocal connections with the PVN (Champagne et al., 1998; Y. Li et al., 2023; Prewitt & Herman, 1998; Sun et al., 1991). As the main output nucleus of the amygdala (Ehrlich et al., 2009), the CeA is considered an integrative hub for emotional responsivity to stress- and threat-related stimuli (Bowen et al., 2023; Gilpin et al., 2015; Kong & Zweifel, 2021; J. Li et al., 2025; Russo & Nestler, 2013; Shackman & Fox, 2016; Šimić et al., 2021). Recent work has identified overexpression of CRH in the CeA in rodents reared in ELA conditions (Dubé et al., 2015), which may be related to observations of neuronal hyperexcitability and seizure-like activity originating in the amygdalar area in the same animals. Remarkably, knockdown of CRH in the CeA of male rodents during adolescence normalizes social play behavior and sucrose preference (Bolton, Molet, et al., 2018), which are measures of anhedonia-like behavior.

Although both the CeA and PVN maintain large, dense populations of CRH+ neurons, there are inherent differences in CRH+ neurons that have been observed between the regions. In the PVN, CRH+ neurons co-express glutamate, the primary excitatory neurotransmitter (Dabrowska et al., 2013; Hrabovszky et al., 2005; Short et al., 2023a). In the CeA, however, CRH+ neurons co-express GABA, the primary inhibitory neurotransmitter (Partridge et al., 2016; Pomrenze et al., 2015). Furthermore, these two populations of CRH+ neurons display differences in morphological characteristics: PVN-CRH+ neurons maintain a bipolar morphology with short dendrites and small somas, whereas CeA-CRH+ neurons exhibit a spiny morphology with larger somas and longer, more complex dendrites (Cassell & Gray, 1989; Wang et al., 2021). Taken together, these striking differences suggest that the neuro-developmental trajectory of these regions, and the effect that ELA has on this development, may be different.

Here, we aim to characterize the neurodevelopmental consequences of ELA on CeA-CRH+ neuronal maturation. We found striking differences in the developmental trajectory of synaptic and volumetric properties of CeA-CRH+ neurons, both at baseline and in response to ELA, that differ from the previously characterized development of PVN-CRH+ neurons. We also find that, unlike the PVN, ELA does not impact excitatory synapses onto CeA-CRH+ neurons, but rather decreases inhibitory synapses onto these neurons, which persists through adolescence and into adulthood within certain cellular compartments. Specifically, we report a specific impact of ELA on somatic inhibitory synapses, which has important implications for the ability of neurons to gate incoming excitatory neurotransmission (Kobayashi et al., 2019). Finally, CeA-CRH+ neuronal volume may change over the course of development in response to aberrant early-life inhibitory synapse formation, perhaps in an attempt to compensate for these synaptic qualities and avoid excitotoxicity.

## 2. Methods

### 2.1 Experimental Model Details

All experiments were performed in accordance with National Institutes of Health (NIH) guidelines and were approved by the Georgia State University Animal Care and Use Committee. All analyses were performed without knowledge of treatment group.

#### 2.1.1 Animals

All mice were housed in quiet, uncrowded conditions on a 12-hr light/dark cycle with ad libitum access to food and water. CRH-Cre+/+ mice (Jax #: 012704; Jackson Laboratory, Bar Harbor, ME) were crossed with tdTomato+/+ (stop-floxed; Ai14; Jax #: 007914) to generate CRH-reporter mice for the entire study. Both male and female offspring were used for all experiments.

#### 2.1.2 Limited bedding and nesting (LBN) model for early-life adversity (ELA)

Experimental dams were checked daily for copulatory plugs and then single-housed in our quiet, temperature-controlled maternal care room on embryonic day (E)17. On the morning of postnatal day (P)2, litters were culled to 8 pups, and dams and their litters were randomly assigned to either a control (CTL) or early-life adversity (ELA) group. Dams in the CTL group were transferred to a standard cage with ∼220 grams of corn cob bedding and one full cotton-square nestlet. Dams in the ELA group were transferred to a cage fitted with a mesh platform (25 x 19 cm, cat # 4700313244; McNichols Co., Atlanta, GA) sitting approximately 2.5 cm above the floor. Bedding was reduced to ∼110 grams and half of a cotton square nestlet was provided (Mroue-Ruiz et al., 2024). The cages for both groups remained undisturbed from P2 until the morning of P10 when the dams and pups were transferred back to standard cages in the colony room for growing up to experimental collection timepoints of P24, P45, and P75. Pups that were collected between P10-P16 remained in the maternal care room after receiving a P10 cage change to avoid the confounding stress of moving to the colony room soon before sacrifice.

### 2.2 Method Details

#### 2.2.1 Fluorescent in situ hybridization (FISH) for CRH

Non-radioactive fluorescent *in situ* hybridization was used to determine whether CeA-CRH+ neurons were present in the region prior to the visibility of the endogenous CRH-tdTomato fluorescent reporter expression observed starting between P8-P10. P4 and P8 mice were euthanized with Euthasol and perfused transcardially with 1x phosphate-buffered saline (PBS; pH = 7.4) followed by 4% paraformaldehyde in 0.1M sodium phosphate buffer (pH = 7.4). Brains were post-fixed for 4 hours and then transferred to 15% sucrose overnight for cryoprotection, followed by 25% sucrose the next day. Tissue was frozen and sectioned coronally into 25-µm thick slices (1:4 series of the CeA and PVN) using a Leica CM1860 cryostat and stored in antifreeze. Sections were washed three times with RNAse-free 1x PBS, and then incubated in 3% H_2_O_2_ for 10 min., followed by another three washes with RNAse-free PBS. Sections were then mounted onto SuperFrost Plus slides (Fisher Scientific) and air dried for 5 min. at room temperature (RT) before placing them into a dry incubator for 60 minutes at 60°C. Slides were dipped into 100% ethanol and left to dry for 5 minutes, after which hydrophobic barriers were drawn around tissue sections. Fluorescent *in situ* hybridization was performed using the RNAscope Multiplex Fluorescent v2 kit (Advanced Cell Diagnostics, Newark, CA, Cat. No. 323110) according to the manufacturer’s instructions for perfused mouse brain tissue. The Mm-Crh probe (Cat No. 316091) was used to detect *Crh* signal, along with positive and negative control probes from the RNAscope Multiplex Fluorescent v2 kit in analogous tissue series for proper signal comparison. Akoya Biosciences Opal 690 fluorophore (Cat No. FP1497001KT) was applied at dilutions optimized for probe expression levels using RNAscope Multiplex TSA buffer (Advanced Cell Diagnostics; Cat. No. 322810). After completing amplification steps, slides were counterstained with DAPI and coverslipped with Fluoromount-G (cat# 00-495802, Invitrogen/ThermoFisher). Sections were stored at 4°C until imaging.

#### 2.2.2 Immunohistochemistry (IHC) for synaptic markers and CRH

P14, P24, P45, and P75 mice of both subjects were euthanized and perfused as described above. Tissue was frozen and sectioned coronally into 40-µm thick slices using a Leica CM1860 cryostat. For immunohistochemistry, floating brain sections were washed 3 times in PBS-T (PBS containing 0.3% Triton X-100, pH = 7.4) and then incubated in 0.9% H_2_0_2_ in PBS-T for 20 min. at RT. To prevent non-specific binding, tissue was then incubated in a blocking solution containing 5% normal donkey serum (NDS) (cat# 017-000-121, Jackson ImmunoResearch, West Grove, PA, USA) for 1 hr. Sections were then incubated in primary antibody solution overnight at 4°C (Table 1). The following day, sections were washed 3 times with PBS-T and incubated in secondary antibody solution for 3 hr. at RT (Table 1). Sections were washed a final 3 times in PBS-T and then stained with DAPI for 1 min., mounted on gelatin-coated slides and coverslipped with Fluoromount-G (cat# 00-495802, Invitrogen/ThermoFisher). For CRH+ neuron labeling, sections were incubated with the primary antibody solution (Table 1) for 72 hours at 4°C, but otherwise used the same methods as described above.

**Table 1:** Summary of antibodies used for immunohistochemical experiments. From left to right: primary antibody, associated concentration and buffer (which is the same for all rows in the table); secondary antibody, associated concentration and buffer (also the same for all rows).

| **Primary Antibody** | **Concentration and buffer** | **Secondary antibody** | **Concentration and buffer** |
|---|---|---|---|
| Guinea pig anti-vGlut2, Millipore Sigma, CAT# AB2251-1 | 1:12,000, 2% NDS, 0.3% Triton X-100 | Donkey anti-guinea pig IgG-647, Jackson ImmunoResearch, CAT# 706-605-148 | 1:1,000, 2% NDS, 0.3% TritonX-100 |
| Rabbit anti-PSD95, Invitrogen/ ThermoFisher, CAT# 51-6900 | 1:1,000 | Dinkey anti-rabbit IgG-488, Invitrogen/ ThermoFisher, CAT# A-21206 | 1:1,000 |
| Rabbit anti-vGAT, Synaptic Systems, CAT# 131-013 | 1:10,000 | Donkey anti-rabbit IgG-647, Jackson ImmunoResearch CAT# NC0254454 | 1:1,000 |
| Guinea pig anti-Gephyrin, Synaptic Systems, CAT# 147-318 | 1:500 | Donkey anti-guinea pig IgG-488, Jackson ImmunoResearch, CAT# 706-545-148 | 1:250 |
| Rabbit anti-CRF, gift from Dr. Wylie W. Vale, The Salk Institute | 1:30,000 | Donkey anti-rabbit IgG-488, Invitrogen/ ThermoFisher, CAT# A-21206 | 1:1,000 |

#### 2.2.3 Confocal imaging and Imaris reconstructions

Images of the lateral portion of the central nucleus of the amygdala (CeA; where CRH+ neurons are most dense) were collected using a Zeiss LSM-780 confocal microscope (Zeiss, Dublin, CA, USA) with a 40x oil objective. 41 z-planes of 212.5 x 212.5 μm were taken at 0.5-µm intervals, and the image frame was digitized at 16-bit using a 1024 x 1024-pixel frame size. The CeA was identified using the CRH-tdTomato reporter to localize the region of interest. For both excitatory and inhibitory synaptic stains at each timepoint, two images were taken for each subject, one from each hemisphere of the brain.

For all timepoints, CRH+ neurons were automatically reconstructed as surfaces and pre- and post-synaptic puncta were reconstructed semi-automatically as spots using fixed voxels and automated background subtraction using Imaris 10.2 (Bitplane, Zurich, Switzerland). Excitatory or inhibitory synapses were assessed as colocalized puncta of either vGlut2 + PSD95 or vGAT+ Gephyrin, respectively, using Imaris’ colocalization function (threshold = 0.5). Puncta were also filtered using Imaris’ shortest distance to surface calculation, setting the maximum included distance to CRH+ neuron surfaces=0 to identify puncta that were specific to CRH+ neurons. These filtered puncta were then colocalized as described above. CRH+ neuron somas were reconstructed as surfaces using Imaris’ native Machine Learning pipeline, allowing for separation of synapses and puncta based on cellular compartment (e.g., soma versus processes), using the filter tool for Imaris’ shortest distance to surface calculation. For synapse colocalization on somas, the same method was used as described above. For filament reconstruction and morphological analysis of CRH+ neurons at P14, Imaris’ filament reconstruction tool was used in Imaris 11.0.1. CRH+ neuron somas were reconstructed using Imaris’ machine learning abilities. Calculation of average soma volume was conducted for each subject only using somas that were fully visible within the ROI. Calculation of estimated per-cell volume and estimated per-cell process volume was conducted by dividing either the total CRH+ neuron volume or total CRH+ neuronal process volume by the total number of cells.

#### 2.2.4 Quantification and Statistical Analysis

Statistical differences were assessed using GraphPad Prism software (GraphPad, San Diego, CA, USA). 2-way ANOVA tests were used to analyze the effects of ELA and sex as independent variables. 3-way repeated-measures ANOVA tests were used to analyze the effects of ELA and sex on neuronal morphology via Sholl intersections at 1-μm radius intervals. Significant (p<0.05) or trending (p≤0.1) interactions were followed by Šídák post hoc tests within each sex to compare CTL and ELA groups. Grubbs’ test was used to remove outliers (threshold α<0.05), and data are presented as mean±SEM. All experiments were performed blindly without prior knowledge of the experimental group.

## 3. Results

### 3.1 CRH+ neurons in the CeA exhibit a different developmental trajectory than in the PVN

Our previous work in the PVN investigated the effects of ELA on the synapse development of CRH+ neurons at P10 (Bolton et al., 2022), as this coincides with the end of the ELA experience. Indeed, even earlier at P8, the PVN exhibits robust signal for both CRH-tdTomato reporter expression and CRH immunolabeling (Figure 1A). Surprisingly, upon investigation of the developmental timeline of CeA-CRH+ neurons, we find no expression of CRH-tdTomato nor CRH immunolabeling in the CeA at P8 (Figure 1A). By P14, we find that CRH-tdTomato and CRH immunolabeling is consistently evident in the CeA (Figure 1B), suggesting that the developmental time course of CRH+ neurons in the CeA occurs later than in the PVN.

**Figure 1:**
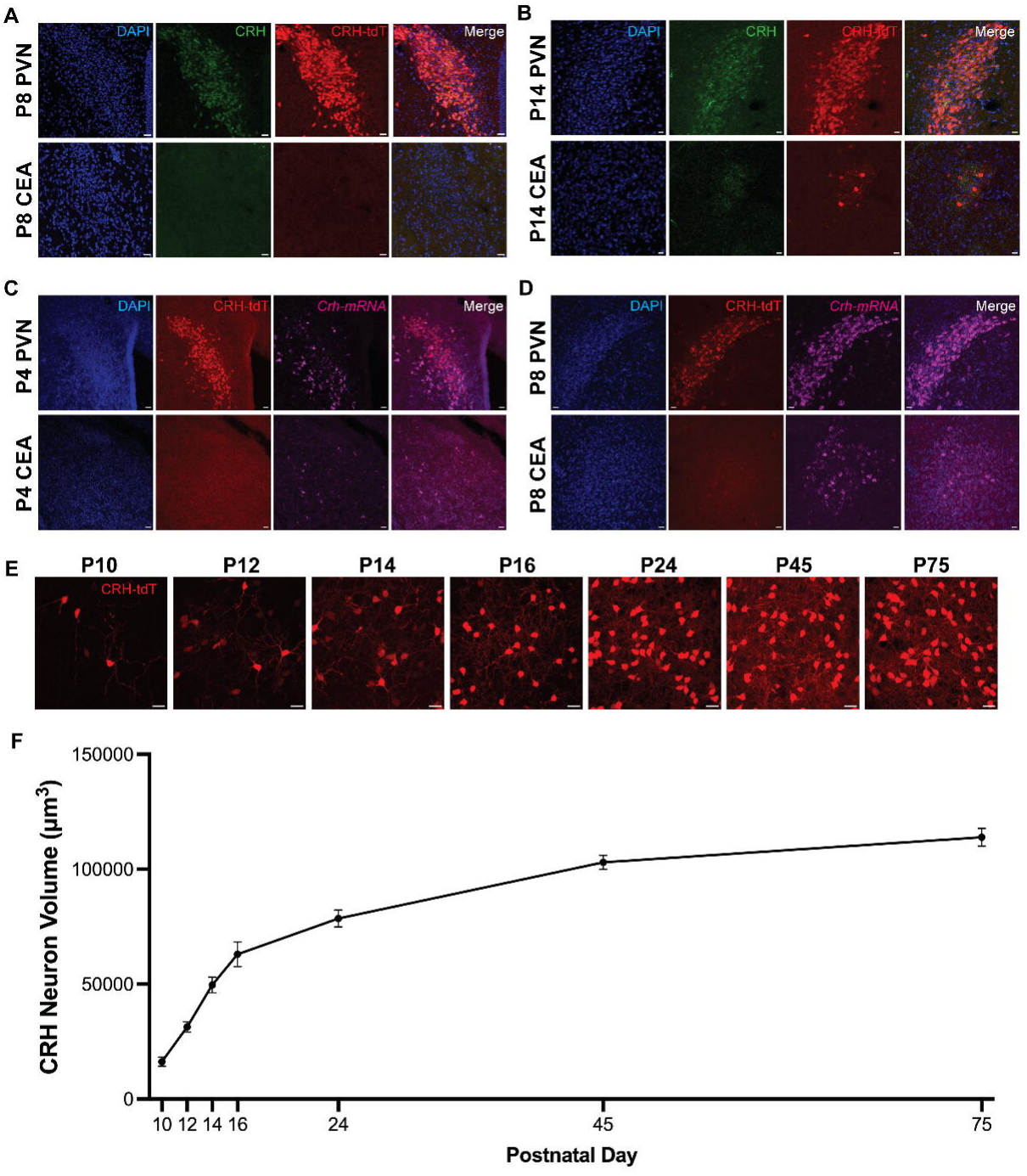
CRH+ neurons in the CeA have a different developmental trajectory than in the PVN, and CRH+ neuron volume continues to increase through adolescence and into early adulthood. A) Representative images of CRH-tdTomato expression (red) compared to CRH peptide labeling with immunohistochemistry (green) in the PVN and the CeA, respectively, at P8 and B) P14. C) Representative images of CRH-tdTomato reporter expression (red) compared to *Crh* mRNA labeling with fluorescent in-situ hybridization (magenta) in the PVN and the CeA at P4 and D) P8, respectively. E) Representative images of CRH-tdTomato expression (red) throughout the course of development from when tdTomato+ CeA-CRH+ neurons first appear, at P10, P12, P14, P16, P24, P45, and P75. F) Quantification of CRH+ neuronal volume (μm^3^) across development (n=12-36 per age). Data are mean±SEM; scale bars=20 μm.

Since CRH-tdTomato reporter expression is tied to protein production, we asked whether CeA-CRH+ neurons have delayed translation of *Crh* mRNA, or if CRH+ neurons are simply not present in the region until later in development. Thus, fluorescent in-situ hybridization for *Crh* was conducted at P4 and P8 in both the PVN and CeA. At both P4 and P8, the PVN displays robust expression of CRH-tdTomato and *Crh mRNA* (Figure 1C-D). Conversely, at both P4 and P8, the CeA has little to no expression of CRH-tdTomato, but *Crh* mRNA is detected at moderate levels at P4 in the region, and high levels at P8. These results indicate that CRH+ neurons are indeed present in the CeA early in development, but translation from mRNA to protein is delayed until later in the postnatal period.

To better quantify the time course of CRH protein levels and assess whether ELA impacted CRH+ neuronal development in the CeA, we sampled CRH+ neuronal volume at multiple time points from P10-P75 (Figure 1E). Because we found no differences in the slopes between experimental groups when comparing early life (P10-P16) and pre-pubertal adolescence through adulthood (P24-P75; Figure S1), slopes were pooled across groups (Figure 1F). Total CRH+ neuronal volume rapidly increases in early life (P10-P16; slope = 7919) and gradually increases through adolescence and early adulthood (P24-P75; slope = 671.7; Figure 1F; significant difference between slopes; F(1,3)=45.46; p=0.0067).

### 3.2 ELA does not alter excitatory synapse number onto CeA-CRH+ neurons

After identifying the early-life timepoint in which CRH+ neuron number and volume in the CeA reaches a critical mass to make analysis of synaptic changes possible, excitatory synapses were measured in early life (P14), pre-pubertal adolescence (P24), peri-pubertal adolescence (P45), and adulthood (P75; Figure 2A).

**Figure 2:**
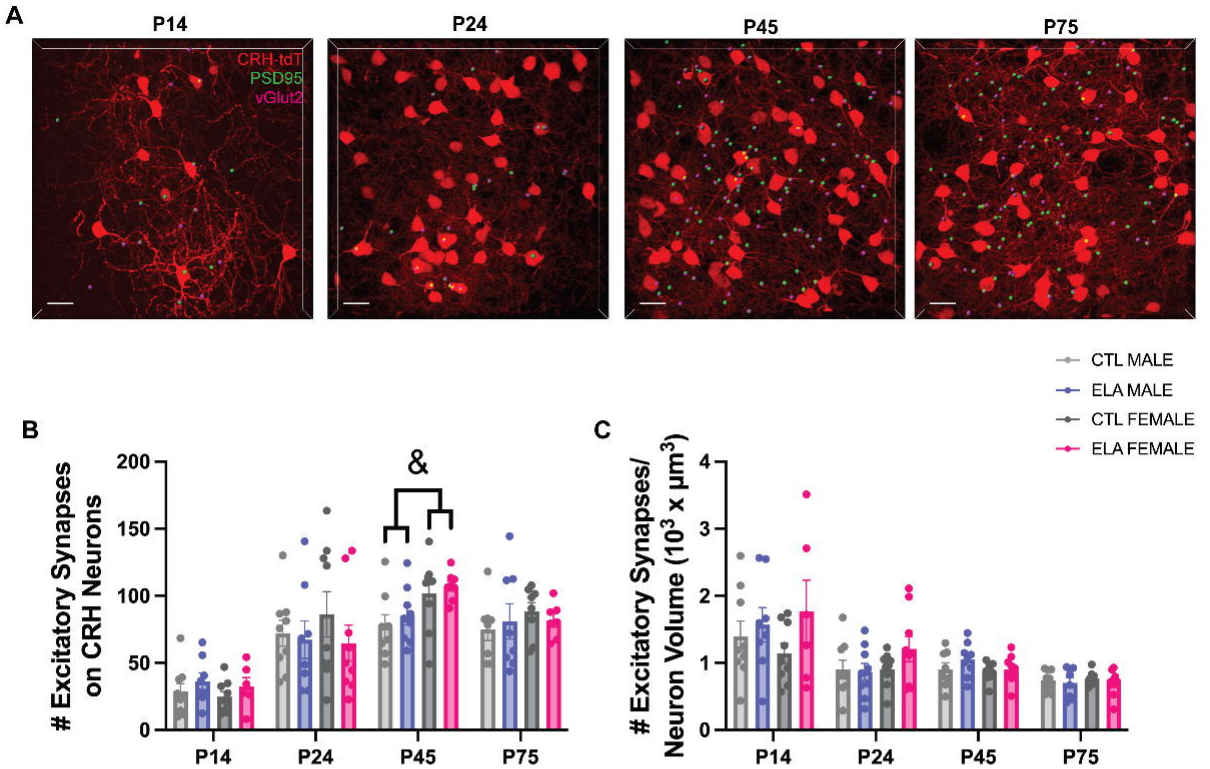
ELA does not alter excitatory synapses onto CeA-CRH+ neurons. A) Representative images of excitatory synapses (colocalization of 3D-reconstructed spots in Imaris: post-synaptic PSD95 in green and pre-synaptic vGut2 in magenta) onto CeA-CRH+ neurons (red) at P14, P24, P45, and P75, respectively. B) Females have an increased number of excitatory synapses onto CeA-CRH+ neurons at P45 compared to males. C) When normalizing the number of excitatory synapses onto CeA-CRH+ neurons by CRH neuronal volume, there are no observed differences in excitatory synaptic density between groups. Data are mean±SEM; scale bars=20 μm; ^&^p<0.05, significant main effect of sex.

Based on prior work that identified an increase in excitatory synapses onto PVN-CRH+ neurons after ELA (Bolton et al., 2022) and hyperexcitability in the juvenile amygdala after ELA (Dubé et al., 2015), we predicted that CeA-CRH+ neurons would also exhibit increased excitatory synapses. Unexpectedly, we find that ELA does not impact the raw number of excitatory synapses onto CeA-CRH+ neurons at any timepoint (Figure 3B). Furthermore, when accounting for the total volume of CeA-CRH+ neurons present in each image because this can vary, the density of excitatory synapses onto CeA-CRH+ neurons is also not impacted by ELA at any timepoint (Figure 3C).

**Figure 3:**
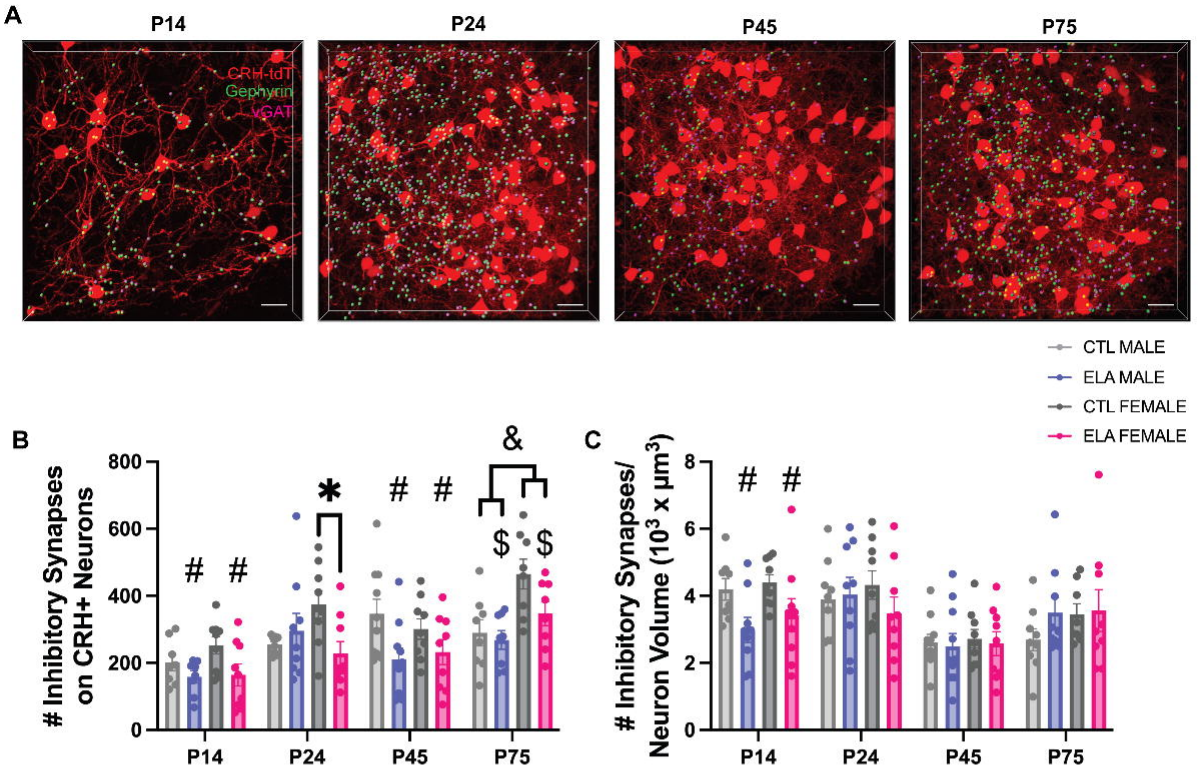
ELA decreases inhibitory synapse number onto CeA-CRH+ neurons. A) Representative images of inhibitory synapses (colocalization of 3D-reconstructed spots in Imaris: post-synaptic gephyrin in green and pre-synaptic vGAT in magenta) onto CeA-CRH+ neurons (red) at P14, P24, P45, and P75, respectively. B) ELA decreases inhibitory synapses at P14 and P45 in both males and females, and ELA decreases inhibitory synapses in females only at P24. At P75, females have an increased baseline number of inhibitory synapses overall compared to males, and ELA tends to decrease inhibitory synapses in both sexes. C) When normalizing the number of inhibitory synapses onto CeA-CRH+ neurons by CRH+ neuronal volume, ELA decreases the density of inhibitory synapses onto CeA-CRH+ neurons at P14 only. Data are mean±SEM; scale bars=20 μm; ^#^p<0.05= significant main effect of ELA, ^&^p<0.05= significant main effect of sex, *p<0.05= significant post hoc test, ^$^p=0.06, trend for main effect of ELA.

Interestingly, at P45, females have a significant increase in the number of excitatory synapses onto CeA-CRH+ neurons compared to males overall (significant main effect of sex; F(1,30)=9.705, p=0.004), but this is normalized when accounting for CRH+ neuronal volume (p>0.2).

### 3.3 ELA decreases the number of inhibitory synapses onto CeA-CRH+ neurons

Although ELA did not impact excitatory synapses onto CeA-CRH+ neurons, the CeA is a largely inhibitory region in which CRH+ neurons co-release GABA (Pomrenze et al., 2015) and could thus be vulnerable to ELA-induced changes in inhibitory synapses. Thus, inhibitory synapses were measured at the same time points as before (Figure 3A) in the same subjects in which excitatory synapses were measured.

Notably, inhibitory synapses are impacted by ELA to some extent across all timepoints. ELA significantly reduces the number of inhibitory synapses onto CeA-CRH+ neurons at P14 and P45 (significant main effect of ELA; F_P14_(1,30)=6.218, p=0.02; F_P45_(1,34)=7.648, p=0.009), with a similar tendency to reduce inhibitory synapses at P75 (trend for a main effect of ELA; F_P75_(1,29)=3.734, p=0.06). At P24, only ELA females, but not males, have decreased inhibitory synapses (significant interaction of ELA x sex; F_P24_(1,31)=5.948, p=0.02, post-hoc, p=0.02). When accounting for total CRH+ neuronal volume, inhibitory synapse density is only significantly decreased by ELA at P14, the timepoint closest to the ELA experience (significant main effect of ELA; F _P14_(1,30)=16.14, p=0.0004).

In terms of baseline sex differences, females have more inhibitory synapses onto CeA-CRH+ neurons at P75 compared to males overall (significant main effect of sex; F(1,29)=12.21, p=0.001), but this is normalized when accounting for CRH+ neuronal volume.

### 3.4 CeA-CRH+ neuron volume may change to compensate for ELA-induced changes in inhibitory synapse development

Given the dramatic differences in the effects of ELA on inhibitory synapse number compared to inhibitory synapse density throughout the time course of development, we sought to characterize the development of total CRH+ neuron volume, as well as within different cellular compartments (e.g., on the soma versus processes) in the CeA (Figure 4A).

**Figure 4:**
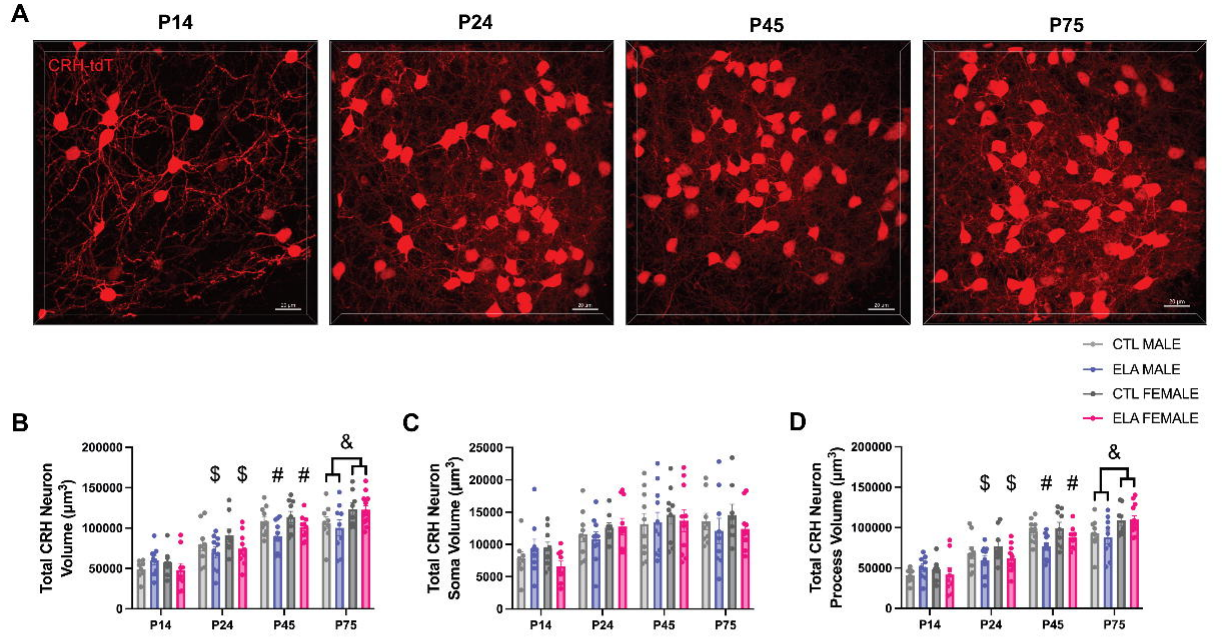
CeA-CRH+ neuronal volume may change to compensate for changes in inhibitory synapse development. A) Representative images of CRH-tdTomato expression (red) in the CeA at P14, P24, P45, and P75, respectively. B) ELA tends to decrease CRH+ neuronal volume in the CeA at P24 (p=0.09) and causes a significant decrease in volume at P45. At P75, females display increased CRH+ neuronal volume in the CeA overall compared to males. C) ELA does not impact total CRH+ neuron soma volume at any sampled timepoint. D) ELA tends to decrease total CRH+ neuronal process volume in the CeA at P24 (p=0.06) and causes a significant decrease at P45. At P75, females exhibit increased baseline CRH+ neuronal volume in the CeA overall. Data are mean ± SEM; scale bars=20 μm; ^#^p<0.05= significant main effect of ELA, ^&^p<0.05= significant main effect of sex, ^$^p<0.1, trend for main effect of ELA.

Total CRH+ neuronal volume in the CeA is not different between groups at P14 (Figure 4B), but ELA does result in decreased total CRH+ neuron volume at P24 (trend for a main effect of ELA; F(1,34)=3.144, p=0.09) and P45 (significant main effect of ELA; F(1,36)=7.726, p=0.009). Strikingly, the only timepoint in which ELA leads to a decrease in both inhibitory synapse number and inhibitory synapse density is at P14, when CRH+ neuronal volume is not impacted by ELA. This suggests that volumetric changes to neuronal compartments may occur to compensate for aberrant inhibitory synaptic development in early life.

To dive deeper into the exact source of these CRH+ neuron volumetric changes, somas were reconstructed using Imaris to parse out the total volume of CRH+ neuron somas vs. processes (Figure 3C-D). Total CRH+ neuron soma volume is not different across development between experimental groups (Figure 3C). Total CRH+ neuron process volume changes parallel those of total CRH+ neuron volume, with ELA leading to decreased process volume at P24 (trend for a main effect of ELA; F_24_(1,34)=3.711, p=0.06) and P45 (significant main effect of ELA; F_45_(1,36)=8.94, p=0.005), suggesting that process volume is the main contributor to total volumetric changes, rather than soma volume.

To understand whether the total volumetric changes were driven by differences in cell number, we counted the number of CRH+ cells and calculated estimations of volume on the per-cell level. At P14, ELA tends to decrease the number of CeA-CRH+ neurons in ELA females only (trend for interaction of ELA x sex; F_P14_(1,31)=3.74, p=0.06, post-hoc, p=0.051), with no effect at any other timepoint (Figure S4A). When dividing the total CRH+ neuronal volume by cell number to create an estimated per-cell volume (Figure S4B), ELA tends to increase the estimated per-cell volume in females at P14 (trend for interaction of ELA x sex; F_P14_(1,29)=3.203, p=0.08, post-hoc, p=0.04), and in both sexes at P75 (trend for main effect of ELA; F_P75_(1,33)=3.714, p=0.06). These results suggest that the impact of ELA may not only be impacting CRH+ neuron development at the population level, but also on a per-cell basis.

To expand on these measurements, volumetric changes in the soma and processes were also analyzed on a per-cell basis. ELA increases the average soma volume of CRH+ neurons at P14 in both sexes (significant main effect of ELA; F_P14_(1,31)=8.685, p=0.006) and at P45 in males (trend for interaction of ELA x sex; F_P45_(1,34)=3.148, p=0.08, post-hoc, p=0.02; Figure S4C). Finally, ELA tends to increase the estimated per-cell process volume in females at P14 (trend for interaction of ELA x sex; F_P14_(1,29)=2.967, p=0.09, post-hoc, p=0.051; Figure S4D). This discernment between population-level and individual per-cell volumetric changes within different cellular compartments clarifies how the development of CRH+ neurons is impacted by ELA. This suggests that, when there are less cells overall, each compartment of an individual cell maintains a larger volume, impacting synapse localization and distribution during the early-life critical period.

At P75, there are some notable baseline sex differences. Females have increased total CRH+ neuron volume at baseline compared to males (significant main effect of sex; F(1,35)=7.024, p=0.01) and increased total CRH+ neuron process volume compared to males (main effect of sex; F(1,35)=8.559, p=0.006).

### 3.5 Somatic inhibitory synapses onto CeA-CRH+ neurons may be especially impacted by ELA

Given the observed differences in CRH+ neuronal volume, both overall and within cellular compartments, we next grouped total inhibitory synapses into those that are on the somas and those that are on the processes (Figure 5A).

**Figure 5:**
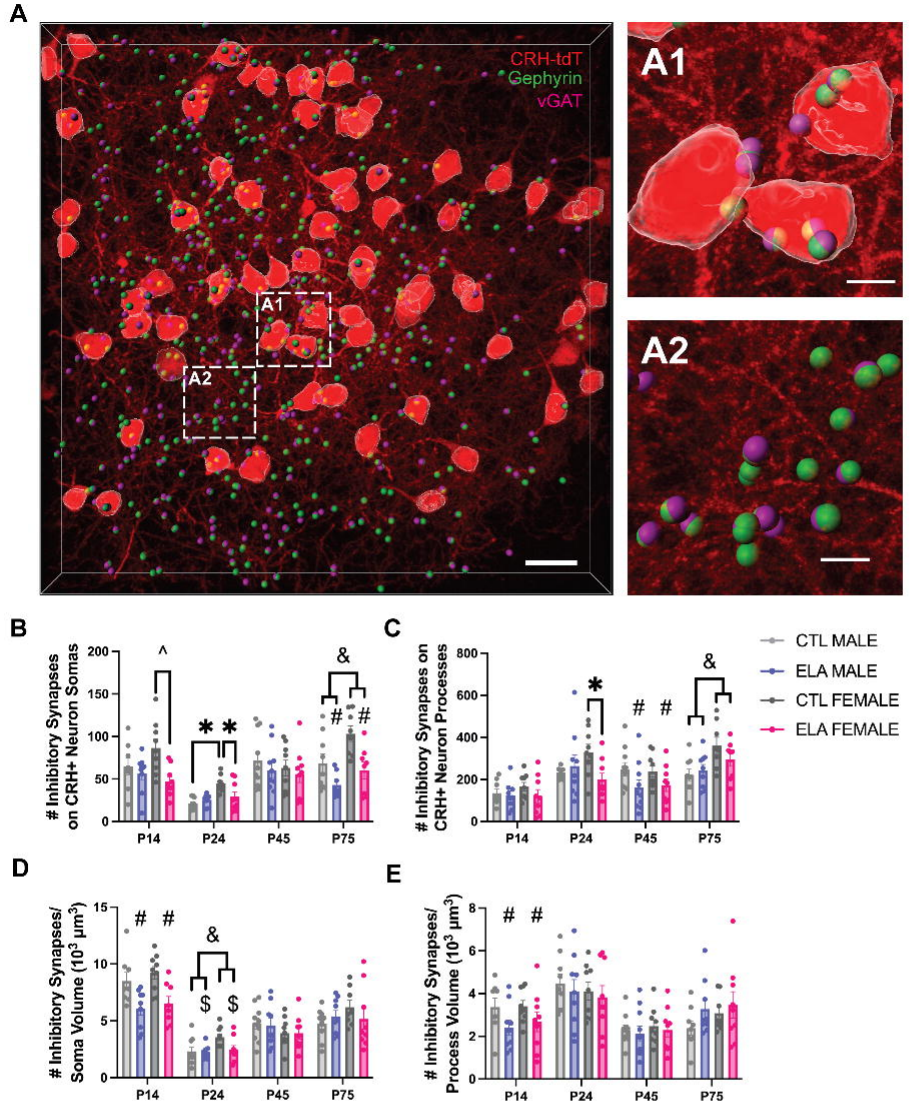
Inhibitory synapses onto CeA-CRH+ neuron somas may be particularly impacted by ELA. A) Representative image of 3D-reconstructed somas of CeA-CRH+ neurons (red with white outlines) and inhibitory synapses (colocalization of 3D-reconstructed spots: post-synaptic gephyrin in green and pre-synaptic vGAT in magenta). Inset A1 shows somatic inhibitory synapses onto CeA-CRH+ neurons, and inset A2 shows inhibitory synapses onto CeA-CRH+ neuron processes. B) ELA decreases the number of somatic inhibitory synapses onto CeA-CRH+ neurons at P14 in females (post hoc p=0.01) and at P75 in both sexes. At P24, females have more somatic inhibitory synapses onto CeA-CRH+ neurons than males at baseline, and ELA females have decreased somatic inhibitory synapses onto CeA-CRH+ neurons compared to their control counterparts. At P75, females have an increased baseline number of somatic inhibitory synapses onto CeA-CRH+ neurons overall compared to males. C) ELA females have fewer inhibitory synapses onto CeA-CRH+ neuronal processes than their control counterparts at P24, and ELA decreases the number of inhibitory synapses onto CeA-CRH+ neuronal processes at P45. At P75, females have an increased number of synapses onto CeA-CRH+ neuronal processes overall compared to males. D) When accounting for soma volume, ELA decreases the density of inhibitory synapses onto the somas of CRH+ neurons at P14. At P24, females have an increased density of somatic inhibitory synapses overall compared to males, and ELA tends to decrease the density of somatic inhibitory synapses. E) When accounting for process volume, ELA leads to a decreased density of inhibitory synapses onto the processes of CRH neurons only at P14 in both sexes. Data are mean±SEM; Scale bar=20 μm (A) or 5 μm (A1 and A2); ^#^p<0.05 = significant main effect of ELA, ^&^p<0.05 = significant main effect of sex, *p<0.05= significant post hoc test, ^p=0.1, trend for post hoc test, ^$^p=0.09, trend for a main effect of ELA.

We first examined the number and density of somatic inhibitory synapses onto CeA-CRH+ neurons (Figure 5B,5D). We find that ELA decreases the number of inhibitory synapses onto CeA-CRH+ neuron somas in females at P14 (trend for interaction of ELA x sex; F_P14_(1,31)=3.499, p=0.07, post hoc, p=0.01) and at P24 (significant interaction of sex x ELA; F_P24_(1,32)=7.499, p=0.01, post hoc, p=0.02). ELA decreases the number of inhibitory synapses onto CeA-CRH+ neuron somas in both sexes at P75 (significant main effect of ELA; F_P75_(1,29)=13.95, p=0.0008). When accounting for CRH+ soma volume, we find that ELA decreases the density of somatic inhibitory synapses in both sexes at P14 (significant main effect of ELA; F_P14_(1,30)=16.97, p=0.0003), while the female-specific ELA effect tends to persist at P24 (trend for interaction of sex x ELA; F_P24_(1,31)=2.454, p=0.1, post hoc, p=0.04).

We next examined the number and density of inhibitory synapses onto the processes of CeA-CRH+ neurons (Figure 5C, 5E). At P24, ELA decreases the number of inhibitory synapses onto the processes of CeA-CRH+ neurons in females (significant interaction of sex and ELA; F_P24_(1,31)=4.6, p=0.04, post hoc, p=0.04). At P45, ELA decreases inhibitory synapses onto the processes of CeA-CRH+ neurons in both sexes (significant main effect of ELA; F_P45_(1,34)=5.522, p=0.02). When accounting for CRH+ neuronal process volume, ELA only decreases inhibitory synapse density on the processes at P14 (significant main effect of ELA; F(1,31)=4.833, p=0.04), as with total CRH+ neuronal volume (Figure 3B-C).

There are notable sex differences in inhibitory synapses within specific cellular compartments throughout development. At P24, females have an increased baseline number (significant interaction of ELA and sex; F_P24_(1,32)=14.72, p=0.01, post hoc, p=0.02) and density of somatic inhibitory synapses onto CeA-CRH+ neurons compared to males (significant main effect of sex; F(1,31)=4.92, p=0.03). At P75, females also have a significantly increased number of inhibitory synapses onto the somas at baseline (significant main effect of sex; F(1,29)=8.053, p=0.008) and processes of CeA-CRH+ neurons compared to males (significant main effect of sex; F(1,30)=9.262, p=0.005). However, these sex differences at P75 are normalized when accounting for cellular compartment volumes.

Altogether, the complex relationship between inhibitory synapse localization, cellular compartment volume, and sex after the ELA experience suggests that early-life synaptic changes due to ELA may shape the neurodevelopmental trajectory of CeA-CRH+ neuronal volumetric changes across development and early adulthood.

### 3.6 CeA-CRH+ neurons do not display differences in branching complexity at P14

Given that the effect of ELA on inhibitory synapses at P14 remains decreased at the level of the whole cell and within cellular compartments, even when accounting for density, we next asked whether the complexity of CeA-CRH+ neurons was impacted by ELA at this early-life timepoint. Using the native filament creation workflow with machine learning capabilities in Imaris, CeA-CRH+ neurons were reconstructed to create arborizations of process extensions and branching from the soma outwards (Figure 6A). When examining the number of Sholl intersections at radii of 1-μm intervals radiating from the somas of CRH neurons, we do not find any differences due to sex or ELA (Figure 6B-D). We then computed the area under the curve (AUC) of Sholl intersections for each group (Figure 6E) and the maximum Sholl intersection radius (Figure 6F) and again do not find differences between groups. We next examined the average total segment length (Figure 6G), the average number of segment branches (Figure 6H), and the average number of segment branch points (Figure 6I), all of which do not display differences between groups. Thus, changes in CeA-CRH+ neuron complexity could not explain the changes in synapses nor cellular compartment volumes that we observed at P14.

**Figure 6:**
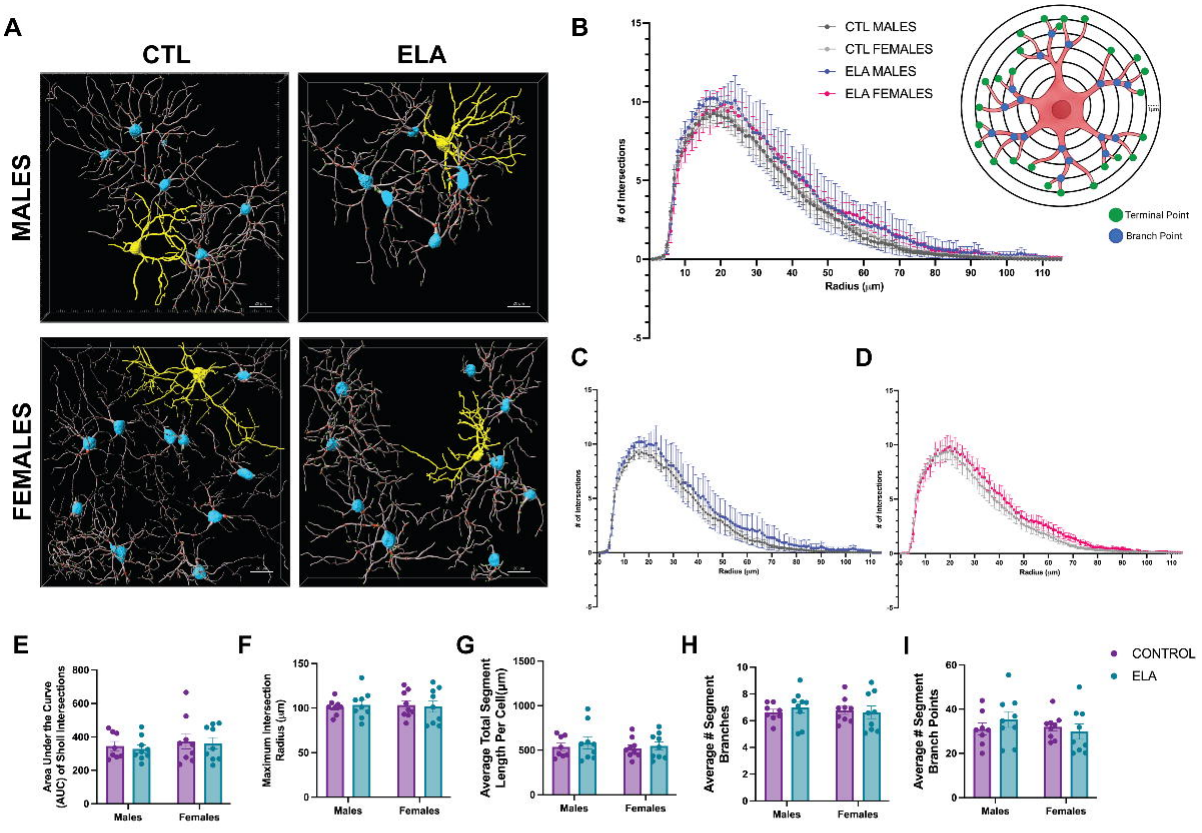
ELA does not impact early-life CeA-CRH+ neuron complexity. A) Representative images of Imaris filament reconstruction of CeA-CRH+ neurons at P14 in all groups (CTL Males, ELA Males, CTL Females, ELA Females). Somas are represented in light blue, whereas processes are represented in gray. Terminal points of processes are represented in green, and branch points are in red (low branching, less than 3 branches) and blue (high branching, 3 or more branches) along the gray processes. In each representative image, a single neuron is selected (yellow) for visualization of individual neuronal complexity. B) Sholl intersections of all groups and representative graphic of morphological Sholl measurements extracted from Imaris. C) Sholl intersections of males and (D) females separately. E) Area under the curve (AUC) of Sholl intersections. F) Maximum intersection radius of Sholl intersection data. G) Average total segment length per cell. H) Average number of segment branches. I) Average number of segment branch points. Data are mean±SEM; Scale bars=20 μm. Created in BioRender. Lichtenstein, H.D. (2027) https://BioRender.com/tpgjsb7

## 4. Discussion

Here, we characterize for the first time the developmental outcomes of ELA on synaptic and volumetric development of CeA-CRH+ neurons in male and female mice. We had previously characterized the effects of ELA on another stress-sensitive region containing a large population of CRH+ neurons, the PVN, and aimed to discover whether the ELA-mediated impacts observed in the PVN are consistent in other stress-sensitive regions. We found a variety of striking differences in terms of the developmental time course of CRH+ neurons, the synaptic subtype impacted by ELA, and the impact of ELA on the relationship between cell size and synaptic density.

### 4.1 CeA-CRH+ neurons have a different developmental trajectory than PVN-CRH+ neurons

We found that CeA-CRH+ neurons have a different developmental time course than that of the PVN, with CRH+ neurons not reaching a critical mass for analysis until P14, as opposed to P4 or earlier in the PVN. When examining the level of CRH-tdTomato signal at P8, which is a significant timepoint used in prior developmental work for PVN-CRH+ neurons (Bolton et al., 2022), the CeA contained almost no CRH-tdTomato. In contrast, by P14, the CeA had clear CRH-tdTomato signal, although still lower levels than the PVN, suggesting that the developmental trajectories of these two stress-sensitive regions are different (Figure 1A-B). Analysis of *Crh* mRNA expression in the CeA and PVN at P4 and P8 further supported the delayed development of CRH+ neurons in the CeA compared to the PVN: while both regions had *Crh* mRNA expression by P4, there was far more expression in the PVN than in the CeA (Figure 1C-D).

Early PVN development is crucial for neonatal survival, energy homeostasis, and endocrine regulation, so it is unsurprising that PVN-CRH+ neurons have an extremely early developmental timeline (Qin et al., 2018). In contrast, CeA-CRH+ neurons are more involved in emotional responses to stress and integration with other sensory inputs, which relies heavily on postnatal experience (Šimić et al., 2021). It has been suggested that early-life closure of the critical period of development of the amygdala can negatively limit opportunities for learning and adaptation, especially in the context of ELA, when the environment later changes from one of deprivation to one of stability (Gee, 2016). Thus, it may be evolutionarily beneficial to have a shorter critical window of PVN-CRH+ neuron development and a relatively longer critical window of CeA-CRH+ neuron development.

Once this differential developmental time course was identified, it was crucial to determine how CeA-CRH+ neuronal growth occurred over the lifespan (Figure 1E). Thus, upon sampling across various ages, it became visually apparent that the rate of volumetric growth of CeA-CRH+ neurons was much faster in the early-life period prior to weaning (P10-P16) than in the adolescent and young-adult periods (P24-P75). Thus, it is likely that the majority of CeA-CRH+ neuronal development occurs during the second and third postnatal weeks, tapering off by the juvenile weanling period.

### 4.2 Unlike PVN-CRH+ neurons, ELA impacts inhibitory synapses onto CeA-CRH+ neurons, but not excitatory synapses

Based on previous work that found that ELA increased excitatory synapses onto PVN-CRH+ neurons (Bolton et al., 2022) and the identification of hyperexcitability and seizure-like activity corresponding with increased CRH production in the CeA (Dubé et al., 2015), we began our characterization of CeA-CRH+ neurons by examining excitatory synapses. To our surprise, ELA did not impact excitatory synapses onto CeA-CRH+ neurons at any point during development.

While the most intuitive source of hyperexcitability of a neuronal population would be an excess of excitatory synapses, this could also come about via a deficit in inhibitory synapses (Chen et al., 2025; Shimojo et al., 2020; Vakilzadeh et al., 2024). Upon investigating inhibitory synapses onto CeA-CRH+ neurons, we found striking effects of ELA across multiple developmental timepoints. ELA led to decreased inhibitory synapses at P14, P45, and to some extent P75, in both sexes, and decreased inhibitory synapses in ELA females at P24 (Figure 3B). Since the CeA is a largely inhibitory region, and the vast majority of CRH-expressing neurons in the CeA are GABAergic, these results suggest that ELA’s effects on CRH+ neuronal development are dependent on the local environment and signaling cues of the brain region they inhabit. These findings of decreased inhibitory inputs onto CeA-CRH+ neurons also support previous functional work identifying seizure-like activity and hyperexcitability originating from the amygdalar region after ELA, in association with increased CRH production (Dubé et al., 2015).

Interestingly, when considering the volume of CeA-CRH+ neurons, we found that ELA only decreased the density of inhibitory synapses at P14 (Figure 3C). This finding suggested to us that although the raw number of inhibitory synapses was diminished long-term as a result of ELA, the neurons themselves may respond to the early-life synaptic deficit via specific changes to their volumetric composition later in development.

### 4.3 Volumetric changes in CeA-CRH+ neurons may arise in response to aberrant inhibitory synaptic development

Based on the compelling dichotomy of the raw synaptic results and the density results across developmental timepoints, we next investigated the volumetric changes of CRH+ neurons over time. Interestingly, we found that ELA decreased total CeA-CRH+ neuronal volume at P24 and P45, but not at P14 (Figure 4B), and the total volume of the processes of CeA-CRH+ neurons indicated the same pattern (Figure 4C). However, total soma volume did not differ and displayed wide variability within experimental groups (Figure 4D). These results suggest that while the changes in total process development likely underlie the total volumetric changes, total soma volume may contribute differently to these effects.

In order to better understand the relationship between neuronal volumetric changes and inhibitory synapses onto CeA-CRH+ neurons, we next investigated these changes on a per-cell basis. While macroscale analysis of a population of cells changing in overall volume may be driven by underlying differences in cell number, changes on a per-cell basis may represent a more biologically relevant variable, as individual cell (especially the soma) volume may influence membrane capacitance and input resistance, ultimately determining depolarization thresholds (Beaulieu-Laroche et al., 2021; Lemus et al., 2015). First, upon examining the number of CRH+ neurons captured in the field of view (FOV), ELA decreased the number of cells in females only at P14, with all other groups across other ages presenting no differences between groups (Figure S4A). These female-specific ELA effects were also observed at P14 as increased estimated per-cell volume and per-cell process volume (Figure S4B-C). These findings suggest that, at least in ELA females at this early-life time point, as the number of cells decreases, the per-cell volume increases, which is likely why we did not observe total volumetric changes by group at this early-life time point. By adulthood (P75), ELA tended to increase the estimated per-cell volume of CeA-CRH+ neurons in both sexes (Figure S4B), but did not impact estimated process volume nor somatic volume per cell at this age.

Interestingly, ELA increased the average somatic volume per cell in both males and females at P14 (Figure S4D), despite no differences in total soma volume (Figure 4D). We also found a sex-specific increase due to ELA in the average somatic volume of CeA-CRH+ neurons in P45 males. It is possible that this may have been influenced by gonadal sex hormones during the peri-pubertal adolescent period, since this was not observed in the pre-pubertal period of P24. Indeed, recent work has found that the LBN model can provoke increased circulating plasma estradiol in adult males, but not females (Eck et al., 2020, 2022). There is also evidence of moderate colocalization of CeA-CRH+ neurons with androgen receptors (Rybka et al., 2023), and previous work has shown that these hormones can influence somatic volume growth, as castration resulted in shrinkage of cell bodies in a neighboring amygdalar region (Morris et al., 2008).

In behavioral work from our lab using the LBN model, we found that the majority of the behavioral impacts of ELA tend to be sex-dependent, with males that experienced ELA displaying increased escape behavior in response to a looming-shadow threat test (Garvin et al., 2026; Short et al., 2023b). Furthermore, behavioral work examining anhedonia-like behavior like social play and sucrose preference, observed an ELA-mediated decrease in sucrose preference and social play behavior in adolescent ELA males, which was normalized after knockdown of *Crh* in the CeA (Bolton, Molet, et al., 2018). Together, these results suggest that there may be sex-dependent effects of ELA that influence the developmental trajectory of CeA-CRH+ neurons, and that differences in circulating sex hormones during puberty may interact with ELA to impact the risk or resilience of developing depressive-like behaviors later in life.

### 4.4 ELA may specifically impact somatic inhibitory synapses onto CeA-CRH+ neurons

Given the specific volumetric changes due to ELA on both the population and per-cell levels, we then compartmentalized our inhibitory synaptic data to better understand synaptic localization on CeA-CRH+ neurons. First, when examining the somatic data, we found that ELA decreases the number of inhibitory synapses onto CeA-CRH+ neuronal somas at P14 and P75 in both sexes, and ELA females had reduced somatic inhibitory synapses at P24 as well (Figure 5B). When accounting for somatic volume, we found that ELA again decreases the density of somatic inhibitory synapses at P14 in both sexes, and tends to do the same at P24, but the effect dissipates by P45 and P75 (Figure 5D). We then examined synapses onto the processes of CRH+ neurons and found that ELA reduced the number of inhibitory synapses on the processes at P45 in both sexes, and at P24 in females only (Figure 5C). When accounting for process volume, ELA decreased the density of inhibitory synapses onto the processes at P14 in both sexes (Figure 5D), which was not observed in the raw synapse count data. Taken together with the volumetric data at P14, these results shed light on the effect of ELA on the relationship between synaptic composition and cellular volume. It seems that, at least in early life, when average somatic volume of CeA-CRH+ neurons is increased in response to ELA, inhibitory synapses are diminished. Given that the density of inhibitory synapses was only impacted on the processes at P14, but diminished somatic inhibitory synapse density persists to some effect through P24, it is possible that somatic inhibition onto CeA-CRH+ neurons is particularly vulnerable to the effects of ELA.

Previous work investigating the effect of ELA on synaptic development of PVN-CRH+ neurons did not find any significant differences in neuronal volume, and did not detect different outcomes of ELA when examining raw synaptic data compared to synaptic density (Bolton et al., 2022; unpublished data). These results diverge from the current experiments that examined CeA-CRH+ volume, synaptic counts, and densities, and is likely due in some regards to the differences in cellular morphology. PVN-CRH+ neurons display a bipolar morphology, whereas CeA-CRH+ neurons display a morphology more similar to medium spiny neurons (Wang et al., 2021). The volume of PVN-CRH+ neurons is largely dictated by their somas, whereas CeA-CRH+ neurons have sprawling processes within the region in addition to their somas. This difference may be why we do not observe an effect of ELA on the volume of PVN-CRH+ neurons, because their total volume is influenced heavily by their soma volume, and CRH soma volume is three times smaller in the PVN than in the CeA (Peng et al., 2017; Wang et al., 2021).

Based on the complexity of CeA-CRH+ neurons relative to PVN-CRH+ neurons, and the observed effect of ELA on inhibitory synapses onto CeA-CRH+ neuron processes during the early-life period, we aimed to examine the effect of ELA on morphological complexity of CeA-CRH+ neurons. We found that ELA did not significantly impact the complexity of CRH+ neurons in either sex (Figure 6), which underscores the specific impact of ELA on somatic composition of CeA-CRH+ neurons as opposed to impacts on the process complexity of these neurons. Altogether, these results highlight the importance of somatic inhibition of CeA-CRH+ neurons, which may be specifically impacted by ELA, and has implications for gating neuronal excitability (Shimojo et al., 2020). Disruptions to these “brakes” on this stress-sensitive population of neurons, which canonically co-release CRH and GABA both locally and in target regions (Partridge et al., 2016; Pomrenze et al., 2015), can have important implications for the proper development of stress-responsive neurocircuitry, ultimately impacting adult behaviors.

### 4.5 Baseline sex differences in the developmental trajectory of CeA-CRH+ neurons

While the focus of this manuscript is to examine the impact of ELA on CeA-CRH+ neuronal development, we also examined sex as a biological variable, given the previously-reported sex-dependent impact of ELA on PVN-CRH+ neurons (Bolton et al., 2022). The majority of the work examining developmental trajectory of CeA-CRH+ neurons has been conducted exclusively in males (Huang et al., 2022; Peng et al., 2017; Wang et al., 2021), warranting the inclusion of females in the characterization of developmental time courses in the wake of ELA. Interestingly, the majority of the observed sex differences reported here arose in peri-pubertal adolescence and adulthood, suggesting that many of these sex differences may have been influenced by the introduction of gonadal sex hormones.

In terms of synaptic development, we found that females overall have a transiently increased number of excitatory synapses at P45, which is normalized by CRH+ neuronal volume (Figure 2B-C), and females also displayed increased baseline levels of inhibitory synapses at P75, which were once again normalized by CRH+ neuronal volume (Figure 3B-C). When examining CRH+ neuronal volume, we observed an increase in the total volume of neurons and total process volume at P75 in females (Figure 4B,D), suggesting that the observed increase in inhibitory synapses at this timepoint was largely due to the increased size of the neurons themselves. Upon examining inhibitory synapses onto the soma vs. the processes of CRH+ neurons, we once again observed an increase in inhibitory synapses both on the somas (Figure 5B) and processes (Figure 5C), which was normalized by their volumes, respectively (Figure 5D-E). Interestingly, females had an increased baseline level of somatic inhibitory synapses at P24 (Figure 5B), which was maintained even when accounting for somatic volume (Figure 5D). These sex differences may reflect the pre-pubertal estradiol surge that occurs by this time in female mice (Brock et al., 2011; Torres et al., 2024), and may orchestrate the later-life sex differences in CeA-CRH+ neuronal volume. It is possible that the previously-identified sex-dependent impact of ELA on startle reflex and CRH activity in the CeA (Demaestri et al., 2024) may be due in part to underlying sex differences in the development of this neuronal population.

### 4.6 Limitations and Future Directions

While the current study is descriptive in nature, this work lays the groundwork for future experiments to examine the mechanistic underpinnings of the effects of ELA on synaptic and volumetric development of CeA-CRH+ neurons. Future work should consider specifically activating CeA-CRH+ neurons in adulthood during stress-related behavioral tests using a chemogenetic or optogenetic approach to determine if preventing the ELA-diminished inhibition of CeA-CRH+ neurons may influence stress-related behaviors reliant on the CeA. Furthermore, previous work had identified that microglia play a causal role in the synaptic development of PVN-CRH+ neurons (Bolton et al., 2022), raising the possibility that microglia may do the same with CeA-CRH+ neurons. Given the observed differences in the effect of ELA on CeA-CRH+ neuronal development, it is possible that the microglia within these regions may also be impacted differently by ELA. Ongoing work in our lab is examining the effect of ELA on microglial interactions with CeA-CRH+ neurons, which will further inform the neurobiological mechanisms of the observed effects.

## 5. Conclusions

In conclusion, the results of this work identify, for the first time, a distinct developmental time course of CeA-CRH+ neurons compared to PVN-CRH+ neurons. Furthermore, we find that ELA specifically decreases inhibitory synapses onto CeA-CRH+ neurons, in contrast to previous work that found that ELA increases excitatory synapses onto PVN-CRH+ neurons. Interestingly, both of these effects result in a “hyper-excitable” state of CRH+ neurons, through two distinct mechanisms. We also found that CeA-CRH+ neurons may compensate for aberrant inhibitory synapse development by fluctuating neuronal volumes at the population level, as well as at the per-cell level. Finally, this work suggests that somatic inhibitory synapses onto CeA-CRH+ neurons may be particularly vulnerable to ELA, which has important implications for the gating of neuronal excitability. In sum, this is the first study that has examined the effect of ELA on the synaptic development of one of the largest stress-sensitive hubs of CRH+ neurons in the brain, and identifies key differences in CeA-CRH+ compared to PVN-CRH+ neuronal maturation.

## Acknowledgements

The authors would like to thank the Division of Animal Resources at Georgia State University for providing exceptional care to our animals. We would also like to acknowledge the Imaging Core Facility at Georgia State University for their excellent support and assistance in this work.

This work was supported by NIMH K99/R00 Pathway to Independence Award #MH120327, Whitehall Foundation Grant #2022-08-051, and NARSAD Young Investigator Grant #31308 from the Brain & Behavior Research Foundation and The John and Polly Sparks Foundation.

## CRediT authorship contribution statement

**Hannah D. Lichtenstein**: Writing – original draft, Visualization, Validation, Project administration, Methodology, Investigation, Formal analysis, Conceptualization. **Lucas M. Smith:** Visualization, Validation, Investigation, Formal analysis. **Khushbo Nabizada:** Visualization, Validation, Investigation, Formal analysis. **Mikayla N. Kendall:** Validation, Investigation, Formal analysis. **Faith Kamau:** Validation, Investigation, Formal analysis. **Sylvie S. Heist:** Methodology, Investigation. **Michelle K. Sequeria:** Visualization, Methodology, Investigation. **Jessica L. Bolton:** Writing – review & editing, Writing – original draft, Visualization, Supervision, Project administration, Methodology, Investigation, Funding acquisition, Formal analysis, Conceptualization.

---

**Figure S1:**
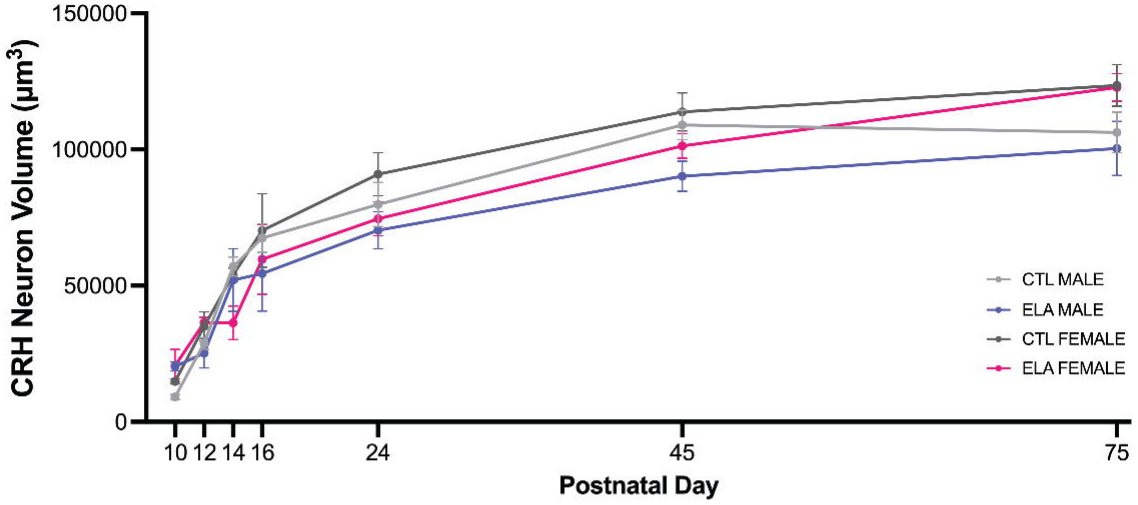
CRH+ neuronal volume increases over the lifespan at different rates. A) Analysis of the slope during early life (P10-P16) and pre-pubertal adolescence through adulthood (P24-P75) do not display differences between experimental groups. P10-P16: no significant difference between groups; F(3,8)=2.7, p=0.1. P24-P75: no significant difference between groups; F(3,4)=0.5760, p=0.7. Data are mean±SEM; n=3-9 per group.

**Figure S4:**
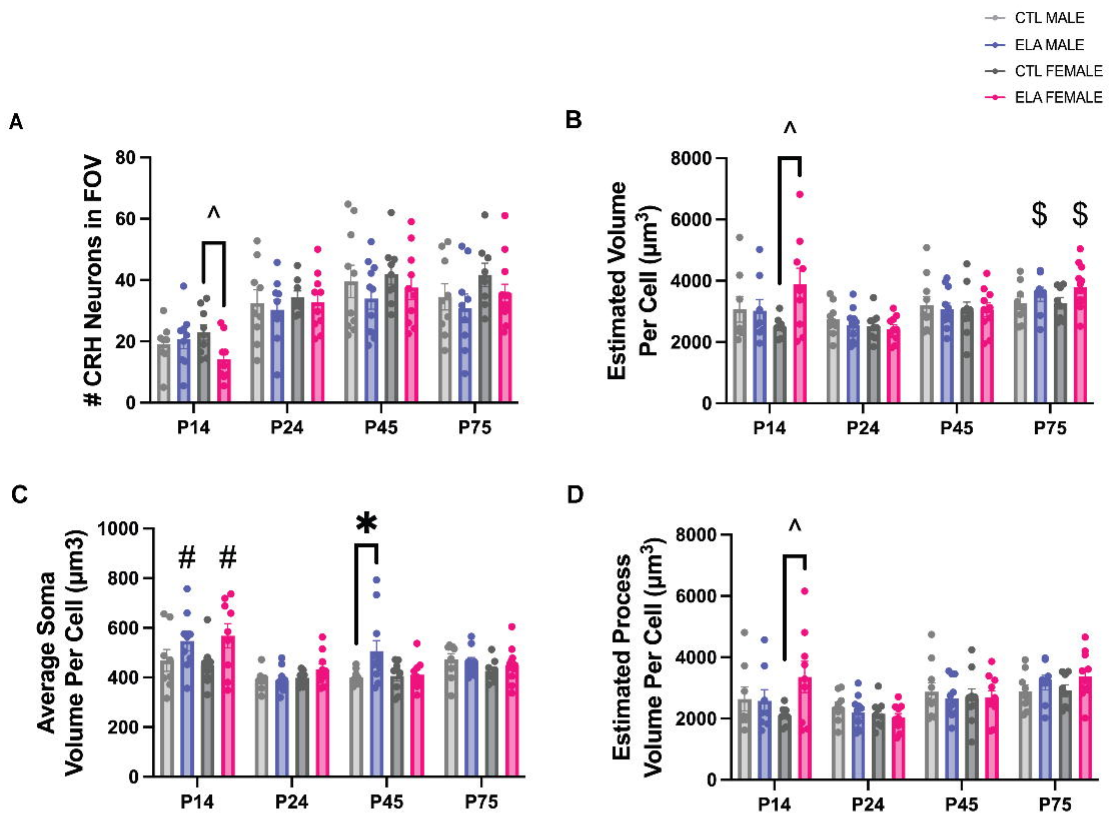
CeA-CRH+ neurons display differences in volume at the per-cell level. A) ELA decreases the total number of CRH+ neurons in females at P14. B) ELA tends to increase the estimated per-cell volume of CRH+ neurons in females at P14 (post hoc p=0.04), and in both sexes at P75. C) ELA increases average per-cell soma volume of CRH+ neurons at P14 in both sexes, and in males at P45. D) ELA tends to increase the estimated per-cell process volume of CRH+ neurons at P14 in females (post hoc p=0.05). Data are mean ± SEM; ^#^p<0.05= significant main effect of ELA, ^p=0.05, trend for post hoc test.

## References

Beaulieu-Laroche, L., Brown, N. J., Hansen, M., Toloza, E. H. S., Sharma, J., Williams, Z. M., Frosch, M. P., Cosgrove, G. R., Cash, S. S., & Harnett, M. T. (2021). Allometric rules for mammalian cortical layer 5 neuron biophysics. Nature, 600(7888), 274–278. 10.1038/s41586-021-04072-3

Bick, J., & Nelson, C. A. (2016). Early Adverse Experiences and the Developing Brain. Neuropsychopharmacology: Official Publication of the American College of Neuropsychopharmacology, 41(1), 177–196. 10.1038/npp.2015.252

Bolton, J. L., Molet, J., Regev, L., Chen, Y., Rismanchi, N., Haddad, E., Yang, D. Z., Obenaus, A., & Baram, T. Z. (2018). Anhedonia Following Early-Life Adversity Involves Aberrant Interaction of Reward and Anxiety Circuits and Is Reversed by Partial Silencing of Amygdala Corticotropin-Releasing Hormone Gene. Biological Psychiatry, 83(2), 137–147. 10.1016/j.biopsych.2017.08.023

Bolton, J. L., Ruiz, C. M., Rismanchi, N., Sanchez, G. A., Castillo, E., Huang, J., Cross, C., Baram, T. Z., & Mahler, S. V. (2018). Early-life adversity facilitates acquisition of cocaine self-administration and induces persistent anhedonia. Neurobiology of Stress, 8, 57–67. 10.1016/j.ynstr.2018.01.002

Bolton, J. L., Short, A. K., Othy, S., Kooiker, C. L., Shao, M., Gunn, B. G., Beck, J., Bai, X., Law, S. M., Savage, J. C., Lambert, J. J., Belelli, D., Tremblay, M.-È., Cahalan, M. D., & Baram, T. Z. (2022). Early stress-induced impaired microglial pruning of excitatory synapses on immature CRH-expressing neurons provokes aberrant adult stress responses. Cell Reports, 38(13), 110600. 10.1016/j.celrep.2022.110600

Bowen, A. J., Huang, Y. W., Chen, J. Y., Pauli, J. L., Campos, C. A., & Palmiter, R. D. (2023). Topographic representation of current and future threats in the mouse nociceptive amygdala. Nature Communications, 14(1), 196. 10.1038/s41467-023-35826-4

Brock, O., Baum, M. J., & Bakker, J. (2011). The Development of Female Sexual Behavior Requires Prepubertal Estradiol. Journal of Neuroscience, 31(15), 5574–5578. 10.1523/JNEUROSCI.0209-11.2011

Brunson, K. L., Kramár, E., Lin, B., Chen, Y., Colgin, L. L., Yanagihara, T. K., Lynch, G., & Baram, T. Z. (2005). Mechanisms of Late-Onset Cognitive Decline after Early-Life Stress. Journal of Neuroscience, 25(41), 9328–9338. 10.1523/JNEUROSCI.2281-05.2005

Cassell, M. D., & Gray, T. S. (1989). Morphology of peptide-immunoreactive neurons in the rat central nucleus of the amygdala. Journal of Comparative Neurology, 281(2), 320–333. 10.1002/cne.902810212

Champagne, D., Beaulieu, J., & Drolet, G. (1998). CRFergic Innervation Of the Paraventricular Nucleus of the Rat Hypothalamus: A Tract-Tracing Study. Journal of Neuroendocrinology, 10(2), 119–131. 10.1046/j.1365-2826.1998.00179.x

Chen, Z.-P., Zhao, X., Wang, S., Cai, R., Liu, Q., Ye, H., Wang, M.-J., Peng, S.-Y., Xue, W.-X., Zhang, Y.-X., Li, W., Tang, H., Huang, T., Zhang, Q., Li, L., Gao, L., Zhou, H., Hang, C., Zhu, J.-N., … Yan, C. (2025). GABA-dependent microglial elimination of inhibitory synapses underlies neuronal hyperexcitability in epilepsy. Nature Neuroscience, 1–14. 10.1038/s41593-025-01979-2

Dabrowska, J., Hazra, R., Guo, J., DeWitt, S., & Rainnie, D. (2013). Central CRF neurons are not created equal: Phenotypic differences in CRF-containing neurons of the rat paraventricular hypothalamus and the bed nucleus of the stria terminalis. Frontiers in Neuroscience, 7. 10.3389/fnins.2013.00156

Danese, A., & McEwen, B. S. (2012). Adverse childhood experiences, allostasis, allostatic load, and age-related disease. Physiology & Behavior, Allostasis and Allostatic Load, 106(1), 29–39. 10.1016/j.physbeh.2011.08.019

Demaestri, C., Pisciotta, M., Altunkeser, N., Berry, G., Hyland, H., Breton, J., Darling, A., Williams, B., & Bath, K. G. (2024). Central amygdala CRF+ neurons promote heightened threat reactivity following early life adversity in mice. Nature Communications, 15(1), 5522. 10.1038/s41467-024-49828-3

Dubé, C. M., Molet, J., Singh-Taylor, A., Ivy, A., Maras, P. M., & Baram, T. Z. (2015). Hyper-excitability and epilepsy generated by chronic early-life stress. Neurobiology of Stress, 2, 10–19. 10.1016/j.ynstr.2015.03.001

Eck, S. R., Ardekani, C. S., Salvatore, M., Luz, S., Kim, E. D., Rogers, C. M., Hall, A., Lee, D. E., Famularo, S. T., Bhatnagar, S., & Bangasser, D. A. (2020). The effects of early life adversity on growth, maturation, and steroid hormones in male and female rats. The European Journal of Neuroscience, 52(1), 2664–2680. 10.1111/ejn.14609

Eck, S. R., Palmer, J. L., Bavley, C. C., Karbalaei, R., Ordoñes Sanchez, E., Flowers, J., Holley, A., Wimmer, M. E., & Bangasser, D. A. (2022). Effects of early life adversity on male reproductive behavior and the medial preoptic area transcriptome. Neuropsychopharmacology, 47(6), 1231–1239. 10.1038/s41386-022-01282-9

Ehrlich, I., Humeau, Y., Grenier, F., Ciocchi, S., Herry, C., & Lüthi, A. (2009). Amygdala Inhibitory Circuits and the Control of Fear Memory. Neuron, 62(6), 757–771. 10.1016/j.neuron.2009.05.026

Garvin, M. M., Kar, U., Kooiker, C. L., & Bolton, J. L. (2026). Deletion of the microglial phagocytic receptor MerTK mimics early-life adversity-induced changes in synapses and behavior in male mice. Brain, Behavior, and Immunity, 133, 106246. 10.1016/j.bbi.2025.106246

Gee, D. G. (2016). Sensitive Periods of Emotion Regulation: Influences of Parental Care on Frontoamygdala Circuitry and Plasticity. New Directions for Child and Adolescent Development, 2016(153), 87–110. 10.1002/cad.20166

Gilles, E. E., Schultz, L., & Baram, T. Z. (1996). Abnormal corticosterone regulation in an immature rat model of continuous chronic stress. Pediatric Neurology, 15(2), 114–119. PubMed (8888044). 10.1016/0887-8994(96)00153-1

Gilpin, N. W., Herman, M. A., & Roberto, M. (2015). The central amygdala as an integrative hub for anxiety and alcohol use disorders. Biological Psychiatry, 77(10), 859–869. 10.1016/j.biopsych.2014.09.008

Gunn, B. G., Cunningham, L., Cooper, M. A., Corteen, N. L., Seifi, M., Swinny, J. D., Lambert, J. J., & Belelli, D. (2013). Dysfunctional astrocytic and synaptic regulation of hypothalamic glutamatergic transmission in a mouse model of early-life adversity: Relevance to neurosteroids and programming of the stress response. The Journal of Neuroscience: The Official Journal of the Society for Neuroscience, 33(50), 19534–19554. 10.1523/JNEUROSCI.1337-13.2013

Heim, C., & Binder, E. B. (2012). Current research trends in early life stress and depression: Review of human studies on sensitive periods, gene–environment interactions, and epigenetics. Experimental Neurology, Special Issue: Stress and Neurological Disease, 233(1), 102–111. 10.1016/j.expneurol.2011.10.032

Hrabovszky, E., Wittmann, G., Turi, G. F., Liposits, Z., & Fekete, C. (2005). Hypophysiotropic Thyrotropin-Releasing Hormone and Corticotropin-Releasing Hormone Neurons of the Rat Contain Vesicular Glutamate Transporter-2. Endocrinology, 146(1), 341–347. 10.1210/en.2004-0856

Huang, C., Wang, Y., Chen, P., Shan, Q.-H., Wang, H., Ding, L.-F., Bi, G.-Q., & Zhou, J.-N. (2022). Single-cell reconstruction reveals input patterns and pathways into corticotropin-releasing factor neurons in the central amygdala in mice. Communications Biology, 5(1), 1–14. 10.1038/s42003-022-03260-9

Insel, T. R. (2009). Translating Scientific Opportunity Into Public Health Impact: A Strategic Plan for Research on Mental Illness. Archives of General Psychiatry, 66(2), 128–133. 10.1001/archgenpsychiatry.2008.540

Ivy, A. S., Rex, C. S., Chen, Y., Dubé, C., Maras, P. M., Grigoriadis, D. E., Gall, C. M., Lynch, G., & Baram, T. Z. (2010). Hippocampal Dysfunction and Cognitive Impairments Provoked by Chronic Early-Life Stress Involve Excessive Activation of CRH Receptors. Journal of Neuroscience, 30(39), 13005–13015. 10.1523/JNEUROSCI.1784-10.2010

Kobayashi, C., Okamoto, K., Mochizuki, Y., Urakubo, H., Funayama, K., Ishikawa, T., Kashima, T., Ouchi, A., Szymanska, A. F., Ishii, S., & Ikegaya, Y. (2019). GABAergic inhibition reduces the impact of synaptic excitation on somatic excitation. Neuroscience Research, 146, 22–35. 10.1016/j.neures.2018.09.014

Kong, M.-S., & Zweifel, L. S. (2021). Central amygdala circuits in valence and salience processing. Behavioural Brain Research, 410, 113355. 10.1016/j.bbr.2021.113355

Lemus, M. B., Bayliss, J. A., Lockie, S. H., Santos, V. V., Reichenbach, A., Stark, R., & Andrews, Z. B. (2015). A Stereological Analysis of NPY, POMC, Orexin, GFAP Astrocyte, and Iba1 Microglia Cell Number and Volume in Diet-Induced Obese Male Mice. Endocrinology, 156(5), 1701–1713. 10.1210/en.2014-1961

Li, J., Li, Z.-A., Tian, H.-M., Tao, S.-S., Zhang, Q., Li, F., & Li, Y.-Q. (2025). Corticotropin-releasing hormone neurons in the central Amygdala: An integrative hub for pain, emotion, and addiction neurobiology. Brain Research, 1863, 149753. 10.1016/j.brainres.2025.149753

Li, Y., Du, W., Liu, R., Zan, G., Ye, B., Li, Q., Sheng, Z., Yuan, Y., Song, Y., Liu, J., & Liu, Z. (2023). Paraventricular nucleus-central amygdala oxytocinergic projection modulates pain-related anxiety-like behaviors in mice. CNS Neuroscience & Therapeutics, 29(11), 3493–3506. 10.1111/cns.14282

Luby, J. L., Baram, T. Z., Rogers, C. E., & Barch, D. M. (2020). Neurodevelopmental Optimization after Early-Life Adversity: Cross-Species Studies to Elucidate Sensitive Periods and Brain Mechanisms to Inform Early Intervention. Trends in Neurosciences, 43(10), 744–751. 10.1016/j.tins.2020.08.001

Luby, J. L., Barch, D., Whalen, D., Tillman, R., & Belden, A. (2017). Association Between Early Life Adversity and Risk for Poor Emotional and Physical Health in Adolescence. JAMA Pediatrics, 171(12), 1168–1175. 10.1001/jamapediatrics.2017.3009

McLaughlin, K. A., Weissman, D., & Bitrán, D. (2019). Childhood Adversity and Neural Development: A Systematic Review. Annual Review of Developmental Psychology, 1, 277–312. 10.1146/annurev-devpsych-121318-084950

Molet, J., Heins, K., Zhuo, X., Mei, Y. T., Regev, L., Baram, T. Z., & Stern, H. (2016). Fragmentation and high entropy of neonatal experience predict adolescent emotional outcome. Translational Psychiatry, 6(1), e702. 10.1038/tp.2015.200

Molet, J., Maras, P. M., Avishai-Eliner, S., & Baram, T. Z. (2014). Naturalistic Rodent Models of Chronic Early-Life Stress. Developmental Psychobiology, 56(8), 1675–1688. 10.1002/dev.21230

Morris, J. A., Jordan, C. L., & Breedlove, S. M. (2008). Sexual dimorphism in neuronal number of the posterodorsal medial amygdala is independent of circulating androgens and regional volume in adult rats. Journal of Comparative Neurology, 506(5), 851–859. 10.1002/cne.21536

Mroue-Ruiz, F. H., Garvin, M., Ouellette, L., Sequeira, M. K., Lichtenstein, H., Kar, U., & Bolton, J. L. (2024). Limited Bedding and Nesting as a Model for Early-Life Adversity in Mice. JoVE (Journal of Visualized Experiments), (209), e66879. 10.3791/66879

Partridge, J. G., Forcelli, P. A., Luo, R., Cashdan, J. M., Schulkin, J., Valentino, R. J., & Vicini, S. (2016). Stress increases GABAergic neurotransmission in CRF neurons of the central amygdala and bed nucleus stria terminalis. Neuropharmacology, 107, 239–250. 10.1016/j.neuropharm.2016.03.029

Peng, J., Long, B., Yuan, J., Peng, X., Ni, H., Li, X., Gong, H., Luo, Q., & Li, A. (2017). A Quantitative Analysis of the Distribution of CRH Neurons in Whole Mouse Brain. Frontiers in Neuroanatomy, 11. 10.3389/fnana.2017.00063

Pomrenze, M. B., Millan, E. Z., Hopf, F. W., Keiflin, R., Maiya, R., Blasio, A., Dadgar, J., Kharazia, V., De Guglielmo, G., Crawford, E., Janak, P. H., George, O., Rice, K. C., & Messing, R. O. (2015). A Transgenic Rat for Investigating the Anatomy and Function of Corticotrophin Releasing Factor Circuits. Frontiers in Neuroscience, 9. 10.3389/fnins.2015.00487

Prewitt, C. M. F., & Herman, J. P. (1998). Anatomical interactions between the central amygdaloid nucleus and the hypothalamic paraventricular nucleus of the rat: A dual tract-tracing analysis. Journal of Chemical Neuroanatomy, 15(3), 173–186. 10.1016/S0891-0618(98)00045-3

Qin, C., Li, J., & Tang, K. (2018). The Paraventricular Nucleus of the Hypothalamus: Development, Function, and Human Diseases. Endocrinology, 159(9), 3458–3472. 10.1210/en.2018-00453

Rice, C. J., Sandman, C. A., Lenjavi, M. R., & Baram, T. Z. (2008). A novel mouse model for acute and long-lasting consequences of early life stress. Endocrinology, 149(10), 4892–4900. 10.1210/en.2008-0633

Russo, S. J., & Nestler, E. J. (2013). The brain reward circuitry in mood disorders. Nature Reviews Neuroscience, 14(9), 609–625. 10.1038/nrn3381

Rybka, K. A., Lafrican, J. J., Rosinger, Z. J., Ariyibi, D. O., Brooks, M. R., Jacobskind, J. S., & Zuloaga, D. G. (2023). Sex differences in androgen receptor, estrogen receptor alpha, and c-Fos co-expression with corticotropin releasing factor expressing neurons in restrained adult mice. Hormones and Behavior, 156, 105448. 10.1016/j.yhbeh.2023.105448

Shackman, A. J., & Fox, A. S. (2016). Contributions of the Central Extended Amygdala to Fear and Anxiety. The Journal of Neuroscience: The Official Journal of the Society for Neuroscience, 36(31), 8050–8063. 10.1523/JNEUROSCI.0982-16.2016

Shimojo, M., Takuwa, H., Takado, Y., Tokunaga, M., Tsukamoto, S., Minatohara, K., Ono, M., Seki, C., Maeda, J., Urushihata, T., Minamihisamatsu, T., Aoki, I., Kawamura, K., Zhang, M.-R., Suhara, T., Sahara, N., & Higuchi, M. (2020). Selective Disruption of Inhibitory Synapses Leading to Neuronal Hyperexcitability at an Early Stage of Tau Pathogenesis in a Mouse Model. The Journal of Neuroscience: The Official Journal of the Society for Neuroscience, 40(17), 3491–3501. 10.1523/JNEUROSCI.2880-19.2020

Short, A. K., & Baram, T. Z. (2019). Early-life adversity and neurological disease: Age-old questions and novel answers. Nature Reviews. Neurology, 15(11), 657–669. 10.1038/s41582-019-0246-5

Short, A. K., Thai, C. W., Chen, Y., Kamei, N., Pham, A. L., Birnie, M. T., Bolton, J. L., Mortazavi, A., & Baram, T. Z. (2023a). Single-Cell Transcriptional Changes in Hypothalamic Corticotropin-Releasing Factor–Expressing Neurons After Early-Life Adversity Inform Enduring Alterations in Vulnerabilities to Stress. Biological Psychiatry Global Open Science, 3(1), 99–109. 10.1016/j.bpsgos.2021.12.006

Short, A. K., Thai, C. W., Chen, Y., Kamei, N., Pham, A. L., Birnie, M. T., Bolton, J. L., Mortazavi, A., & Baram, T. Z. (2023b). Single-Cell Transcriptional Changes in Hypothalamic Corticotropin-Releasing Factor–Expressing Neurons After Early-Life Adversity Inform Enduring Alterations in Vulnerabilities to Stress. Biological Psychiatry Global Open Science, 3(1), 99–109. 10.1016/j.bpsgos.2021.12.006

Šimić, G., Tkalčić, M., Vukić, V., Mulc, D., Španić, E., Šagud, M., Olucha-Bordonau, F. E., Vukšić, M., & R. Hof, P. (2021). Understanding Emotions: Origins and Roles of the Amygdala. Biomolecules, 11(6), 823. 10.3390/biom11060823

Singh-Taylor, A., Molet, J., Jiang, S., Korosi, A., Bolton, J. L., Noam, Y., Simeone, K., Cope, J., Chen, Y., Mortazavi, A., & Baram, T. Z. (2018). NRSF-dependent epigenetic mechanisms contribute to programming of stress-sensitive neurons by neonatal experience, promoting resilience. Molecular Psychiatry, 23(3), 648–657. PubMed (28070121). 10.1038/mp.2016.240

Stout, S. C., & Nemeroff, C. B. (1994). Stress and psychiatric disorders. Seminars in Neuroscience, 6(4), 271–280. 10.1006/smns.1994.1034

Sun, N., Roberts, L., & Cassell, M. D. (1991). Rat central amygdaloid nucleus projections to the bed nucleus of the stria terminalis. Brain Research Bulletin, 27(5), 651–662. 10.1016/0361-9230(91)90041-H

Tooley, U. A., Bassett, D. S., & Mackey, A. P. (2021). Environmental influences on the pace of brain development. Nature Reviews. Neuroscience, 22(6), 372–384. 10.1038/s41583-021-00457-5

Torres, T., Parmentier, C., Guigon, C. J., Mhaouty-Kodja, S., & Naulé, L. (2024). Effects of minipuberty disruption on the expression of sexual behavior in female mice. Scientific Reports, 14(1), 31297. 10.1038/s41598-024-82653-8

Vakilzadeh, G., Maseko, B. C., Bartely, T. D., McLennan, Y. A., & Martínez-Cerdeño, V. (2024). Increased number of excitatory synapsis and decreased number of inhibitory synapsis in the prefrontal cortex in autism. Cerebral Cortex (New York, NY), 34(13), 121–128. 10.1093/cercor/bhad268

Walker, C.-D., Bath, K. G., Joels, M., Korosi, A., Larauche, M., Lucassen, P. J., Morris, M. J., Raineki, C., Roth, T. L., Sullivan, R. M., Taché, Y., & Baram, T. Z. (2017). Chronic early life stress induced by limited bedding and nesting (LBN) material in rodents: Critical considerations of methodology, outcomes and translational potential. Stress (Amsterdam, Netherlands), 20(5), 421–448. 10.1080/10253890.2017.1343296

Wang, Y., Hu, P., Shan, Q., Huang, C., Huang, Z., Chen, P., Li, A., Gong, H., & Zhou, J.-N. (2021). Single-cell morphological characterization of CRH neurons throughout the whole mouse brain. BMC Biology, 19(1), 47. 10.1186/s12915-021-00973-x

Watson, S., & Mackin, P. (2006). HPA axis function in mood disorders. Psychiatry, Mood Disorders 2, 5(5), 166–170. 10.1383/psyt.2006.5.5.166

